# Satellite cells promote recovery from ACL injury induced muscle atrophy

**DOI:** 10.64898/2026.12.17.774880

**Authors:** Nicholas T. Thomas, Camille R. Brightwell, Christine M. Latham, Alexander R. Keeble, Sara Gonzalez-Velez, Helena C. Weiss, Erin Marshall, Madeline G. O’Daniel, Cameron Scheitzach, Mikaela Wagers, Cassandra Fillman, Austin V. Stone, Yuan Wen, Brian Noehren, Christopher S. Fry

## Abstract

Anterior cruciate ligament (ACL) injury triggers profound and persistent muscle atrophy. Clinical reports identify a concomitant reduction in the pool of satellite cells (SCs). To determine whether the loss of SCs is causative or correlative to muscle atrophy, mice with inducible SC depletion (Pax7^Cre/+^:Rosa26^DTA/+^) underwent unilateral ACL injury. We quantified SC abundance, SC-derived myonuclei, atrophy, and gene expression at bulk tissue and single nucleus resolution during a time-course of recovery. We found SC depletion prolongs atrophy after injury and disrupts the expression of genes involved with myofibril assembly, sarcoplasmic reticulum function, and ion transport when compared to SC replete mice despite minimal evidence for SC-derived myonuclear accrual. Trajectory inference suggests SCs may adopt a terminal transcriptional state to support neuromuscular junction myonuclei. These results support a regulatory role for satellite cells in the recovery of muscle size after injury.

## Introduction

Muscle atrophy resultant from disuse or injury emerges from a diverse set of context-specific molecular queues. Comparably diverse is the chronology of recovery; while muscle size rebounds quickly following resumption of loading after disuse (Sarto et al., 2022; Scott et al., 2020; Turner et al., 2026), the restoration of muscle fiber size after joint injury or surgery is much more prolonged (Brightwell et al., 2023; Flück et al., 2018; Noehren et al., 2016b; White et al., 2024). Within the framework of atrophy across these models, a shared observation has emerged: diminished abundance of satellite cells, muscle stem cells (Arentson-Lantz et al., 2016; Aussieker et al., 2025; Fry et al., 2017a; Noehren et al., 2016a; Parstorfer et al., 2021). Satellite cells play critical roles in the repair and adaptation of skeletal muscle (Fry et al., 2014b; Lepper et al., 2011), and it would stand to reason that satellite cells would contribute to the atrophic process or in the recovery of muscle size.

Preclinical evidence employing the genetic depletion of satellite cells determined that stem cell loss failed to exacerbate atrophy during disuse, nor did loss of satellite cells compromise recovery of muscle size during resumption of loading (Jackson et al., 2012a). Despite these findings, an appreciation of the robust recovery of muscle loss following disuse and the challenges that accompany recovery after joint injury suggests a need remains to establish the correlative or causative role for satellite cell loss during injury-induced atrophy. By establishing that satellite cells may mediate recovery after joint injury, alternative treatment approaches may then be harnessed (Alway et al., 2013; Britto et al., 2020; Guo et al., 2012; Petrocelli et al., 2021).

To that end, we sought to define the effect of satellite cell depletion on recovery in a mouse joint injury model, anterior cruciate ligament transection (ACLT). In a time-course experiment encompassing both acute and chronic injury periods, we employ histomorphometry, quantification of *de novo* DNA synthesis, and bulk and single-nucleus RNA-sequencing in mouse muscle samples, in addition to patient-derived muscle samples. Our findings provide evidence for a regulatory role for satellite cells in the recovery of muscle size after ligament injury.

## Results

### Deficits in satellite cell abundance correlate with muscle fiber atrophy following anterior cruciate ligament reconstruction (ACLR) in patients

Muscle fiber cross-sectional area (CSA) declined 11% following ACL injury in patients and the atrophy was sustained through a 4-month follow-up period following ACLR, with atrophy peaking at 29% (Fig. 1B). Satellite cell abundance also declined by ∼40% following ACL injury and was sustained through the same 4-month period following ACLR (Fig. 1C-D). The change in satellite cell abundance moderately correlated with the change in fiber CSA (Fig. 1E). In isolated muscle fibers, we confirm atrophy of fiber volume (Fig. 1F-G). In spite of the robust volumetric loss there was no change in myonuclear number (Fig. 1H), which resulted in a reduced myonuclear domain (Fig. 1I).

**Figure 1.**
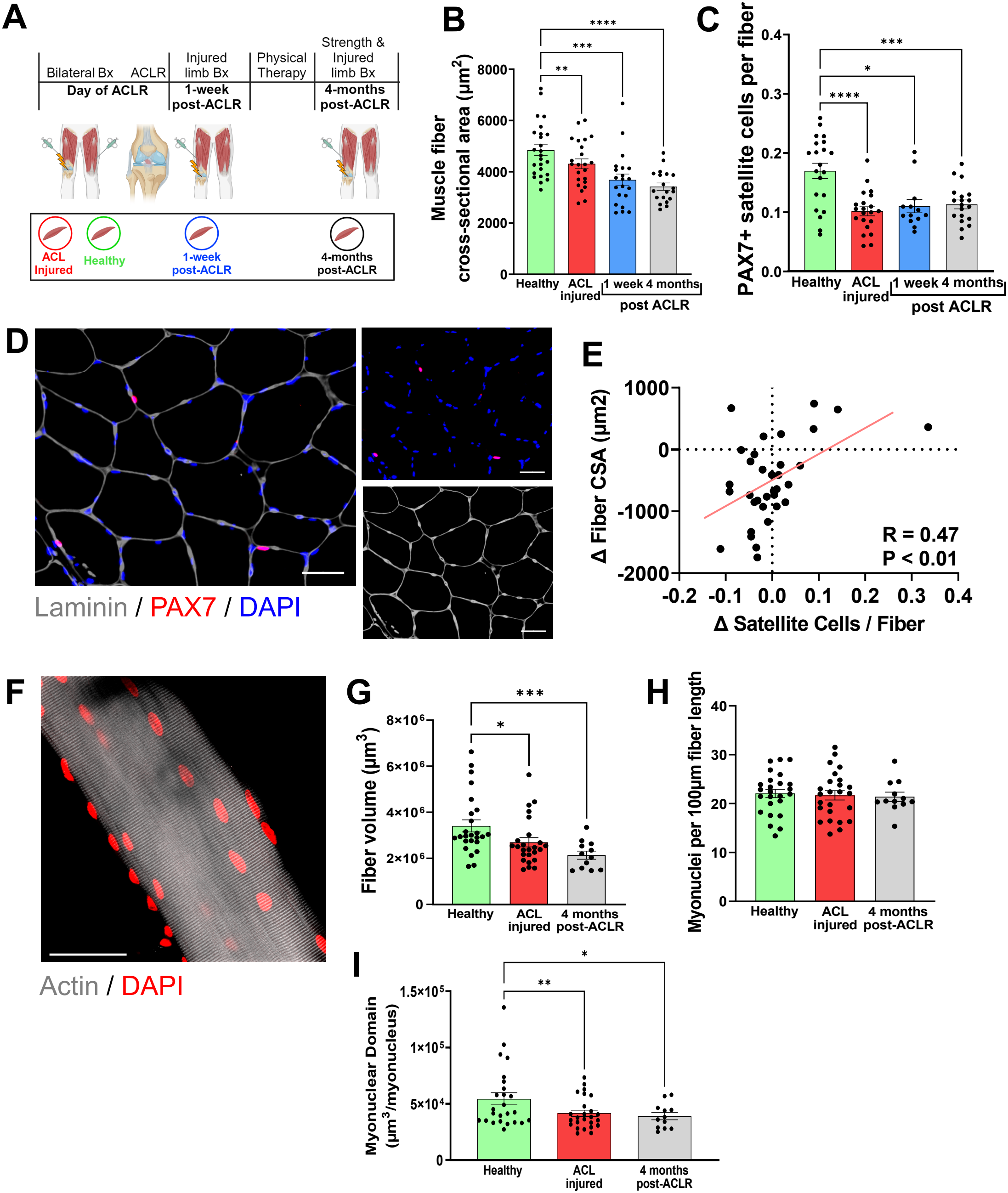
ACL injury involves muscle fiber atrophy and relative decline in satellite cell abundance without loss of myonuclear density in humans. (A) Schematic of human study design: following anterior cruciate ligament (ACL) injury vastus lateralis biopsies were collected from the ACL-injured limb and Healthy limb prior to reconstruction, and from the ACL-injured limb at 1-week and 4-months post- ACL reconstruction (ACLR). (B-C) B) Muscle fiber cross-sectional area and C) PAX7+ (satellite) cell abundance measured for Healthy, ACL injured, 1-week post-ACLR, and 4-months post-ACLR human muscle samples. (D) Representative immunohistochemical image of PAX7 staining in a human quadriceps muscle sample representing Laminin, PAX7, and DAPI. (E) Correlation between change in satellite cell abundance and change in muscle fiber cross-sectional area prior to ACLR. (F) Representative immunohistochemical image of a single human quadriceps muscle fiber. (G-I) G) Muscle fiber volume, H) myonuclear density, and I) myonuclear domain measured on individual muscle fibers from Healthy, ACL injured, and 4-months post-ACLR muscle samples. *p-value < 0.05, **p-value < 0.01, ***p-value < 0.005, ****p-value < 0.001. All scale bars=50µm.

### Satellite cell depletion prolongs atrophy following ACLT in mice

Pax7^CreER/+^:Rosa26^DTA/DTA^ (Pax7-DTA) mice underwent unilateral ACLT and were treated with 5-ethynyl-2’-deoxyuridine (EdU) to estimate satellite cell proliferation and fusion at an acute (7-day) or chronic (28-day) post-injury period (Fig. 2A). Mice that retained a full complement of satellite cells (SC+) showed no effect of ACLT on satellite cell abundance (Fig. 2B-E). Satellite cell-depleted (SC-) mice showed >90% satellite cell depletion (Fig. 2B-C), consistent with previous reports using the Pax7-DTA model (Englund et al., 2020a; Englund et al., 2020b; Fry et al., 2015; Jackson et al., 2015a; Jackson et al., 2012b; McCarthy et al., 2011b; Wen et al., 2021a). 7-days post-ACLT, SC+ and SC- mice had comparable fiber atrophy (SC+: -13%, SC-: -15%; Fig. 2F-G). At 28-days post-ACLT, SC+ mice showed comparable fiber size in the ACLT and Healthy limbs, while SC- mice retained a similar degree of atrophy as was present at 7-days post-ACLT (SC+: -4%, SC-: -12%; Fig. 2H-I). Directly comparing the atrophic response between SC+ and SC- mice revealed a significant group difference (p<0.05, Fig. 2I). SC+ mice demonstrated comparable muscle fiber volume, myonuclear abundance, and myonuclear domain between ACLT and Healthy limbs at 28-days post-ACLT (Fig 2J-L). SC- mice trended toward a decline in muscle fiber volume (p = 0.086), a maintained myonuclear density, and a decline in myonuclear domain (Fig. 2J-L). Myonuclear EdU positivity was assessed to estimate satellite cell proliferation and fusion; very low abundance of EdU^+^ myonuclei were detected across SC+ and SC- mice at 28 days post-ACLT (Fig. 2M-N).

**Figure 2.**
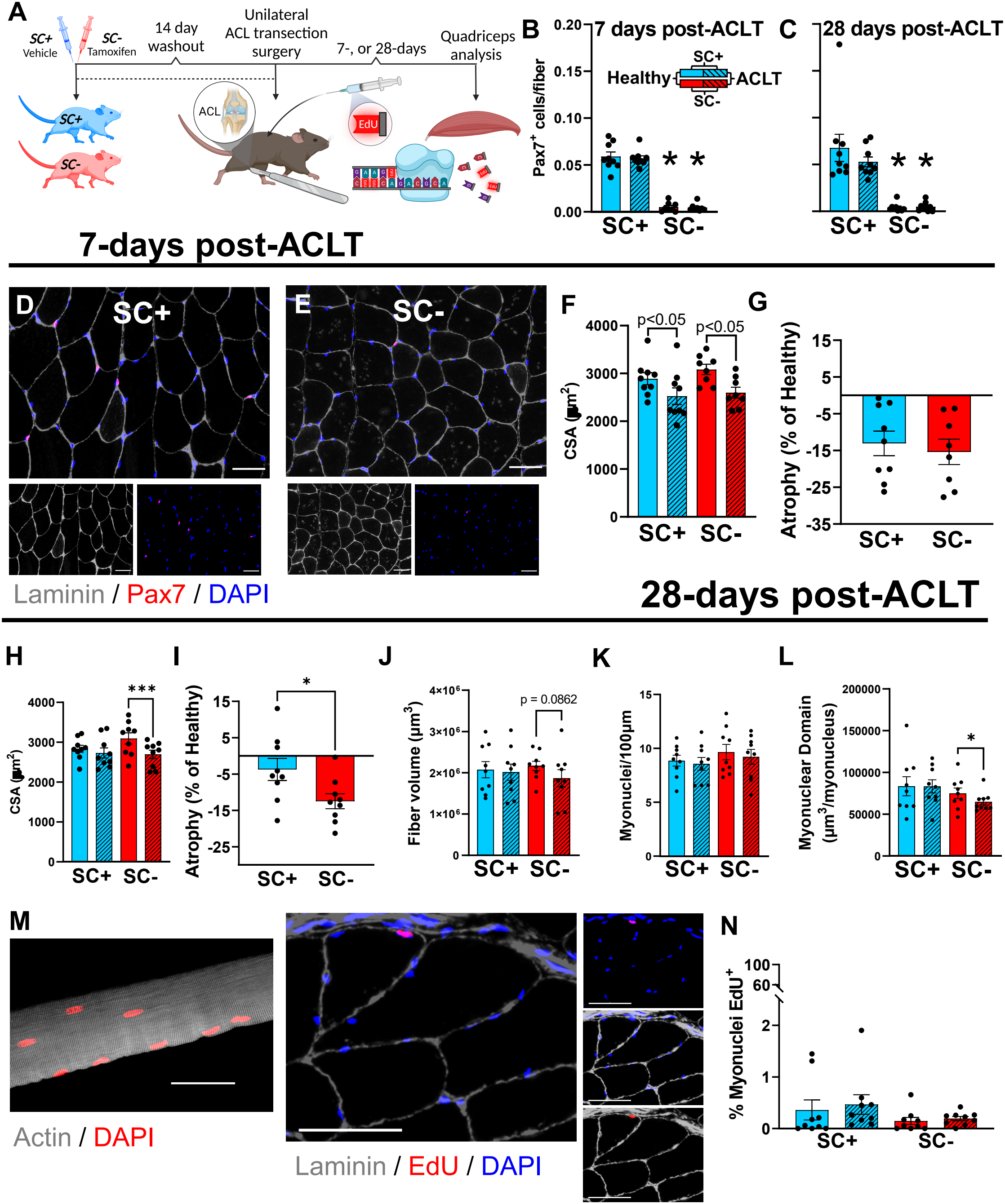
Satellite cell depletion in mice prolongs muscle fiber atrophy in mice after ACL injury. (A) Schematic of mouse study design: mice were randomized to SC+ (Vehicle) or SC- (Tamoxifen) groups prior to unilateral ACL transection surgery where they were further randomized to 7- or 28-days post-ACLT timepoints; 28-days post-ACLT mice were treated with EdU prior to tissue collection. (B-C) Pax7^+^ (satellite) cell abundance in SC+ and SC- mouse Healthy and ACLT limb quadriceps 7-days (B) and 28-days (C) post-ACLT. (D-E) Representative immunohistochemical image of Pax7 staining for D) SC+ and E) SC- mouse quadriceps muscles. (F) Muscle fiber cross-sectional area from SC+ and SC- mouse Healthy and ACLT limb quadriceps 7-days post-ACLT. (G) Quadriceps atrophy of ACLT compared to Healthy limbs at 7-days post-ACLT. (H) Muscle fiber cross-sectional area from SC+ and SC- mouse Healthy and ACLT limb quadriceps 28-days post-ACLT. (I) Quadriceps atrophy of ACLT compared to Healthy limbs at 28-days post-ACLT. (J-L) J) Muscle fiber volume, K) myonuclear density, and L) myonuclear domain measured on individual muscle fibers from SC+ and SC- Healthy and ACLT limb quadriceps 28-days post-ACLT. (M) Representative immunohistochemical image highlighting EdU^+^ myonucleus inside the laminin border. (N) Relative abundance of EdU^+^ myonuclei for SC+ and SC- Healthy and ACLT limb quadriceps at 28-days post-ACLT. *p-value < 0.05, **p-value < 0.01, ***p-value < 0.005, ****p-value < 0.001. All scale bars=50µm.

### Satellite cell depletion disrupts the expression of genes involved with myofibril assembly, sarcoplasmic reticulum function, and ion transport in the ACLT limb

We performed bulk tissue RNA sequencing on SC+ and SC- mice 7-days post-ACLT (n=4 per group). We detected 313 and 1710 DEGs (p < 0.05) for SC+ and SC- mice, respectively with most gene targets being downregulated (Fig. 3A-B). Gene Ontology Biological Processes were selected using upregulated and downregulated DEGs from SC- mice at FDR < 0.05 significance threshold; notably downregulated pathways included Striated Muscle Contraction (GO:BP 0006941), Myofibril Assembly (GO:BP 0030239), Sarcoplasmic Reticulum (GO:BP 0016529), Sodium Ion Transport (GO:BP 0006814), Potassium Ion Transport (GO:BP 0006813), Calcium Ion Transport (GO:BP 0006816), and Neuron Projection (GO:BP 0043005) (Fig. 3C). Genes included in these pathways were also downregulated in the ACLT limb of SC+ mice (Fig. 3C), suggesting that satellite cell depletion exacerbates the transcriptional response to ACLT.

**Figure 3.**
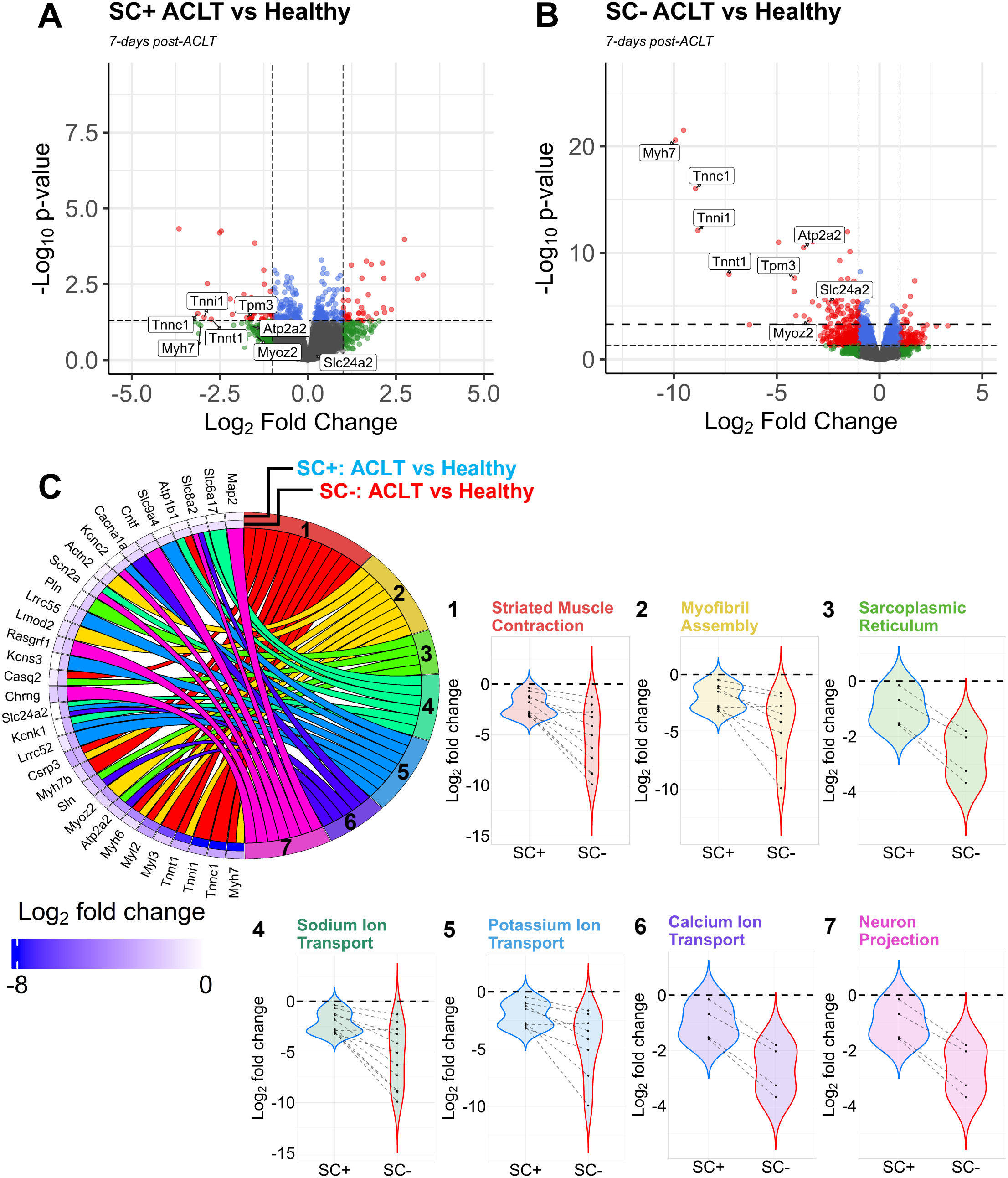
Satellite cell depletion disrupts the expression of genes involved with muscle function in mice after ACL injury. (A-B) Volcano plot of bulk tissue RNA sequencing data from n = 4 SC+ (A) and n = 4 SC- (B) mice 7-days post-ACLT; thin dashed line represents log10(p-value), thick dashed line represents -log10(FDR adj. p-value). (C) Chord plot juxtaposing SC+ and SC- mouse differential gene expression compared to their respective contralateral Healthy limb samples; overrepresented downregulated Gene Ontology pathways included Striated Muscle Contraction (C-1), Myofibril Assembly (C-2), Sarcoplasmic Reticulum (C-3), Sodium Ion Transport (C-4), Potassium Ion Transport (C-5), Calcium Ion Transport (C-6), and Neuron Projection (C-7).

### Single nucleus transcriptomic trajectory inference suggests satellite cells preferentially contribute to subsynaptic myonuclei after ACLT

Single nucleus RNA sequencing (snRNA-seq) of mouse quadriceps muscle was performed at 7-days post-ACLT (Fig. 4A). Pseudotime ordering of satellite cells and myonuclei revealed a transcriptional trajectory toward myotendinous junction (MTJ), neuromuscular junction (NMJ), and Type I myonuclei (Fig. 4B-C). Terminal State analysis was conducted using this transcriptional trajectory to examine satellite cell trajectories towards MTJ, Type I, and NMJ myonuclei (Fig 4D). The terminal state analysis estimates terminal state-directed gene expression across nuclear populations. We identified NMJ-associated transcripts *Col19a1*, *Vav3*, *Ncam1*, and *Utrn* increased in expression as a function of satellite cell absorption probability directed toward the NMJ terminal state (Fig. 4E). To support this concept, we qualitatively identified EdU+ myonuclei in a subsynaptic position in the ACLT limb of SC+ mice (Fig. 4F). We acknowledge the rarity of EdU+ subsynaptic myonuclei given low EdU+ myonuclear abundance in general. Nevertheless, these instances provide some in-situ verification of satellite cell derived myonuclei located at the NMJ.

**Figure 4.**
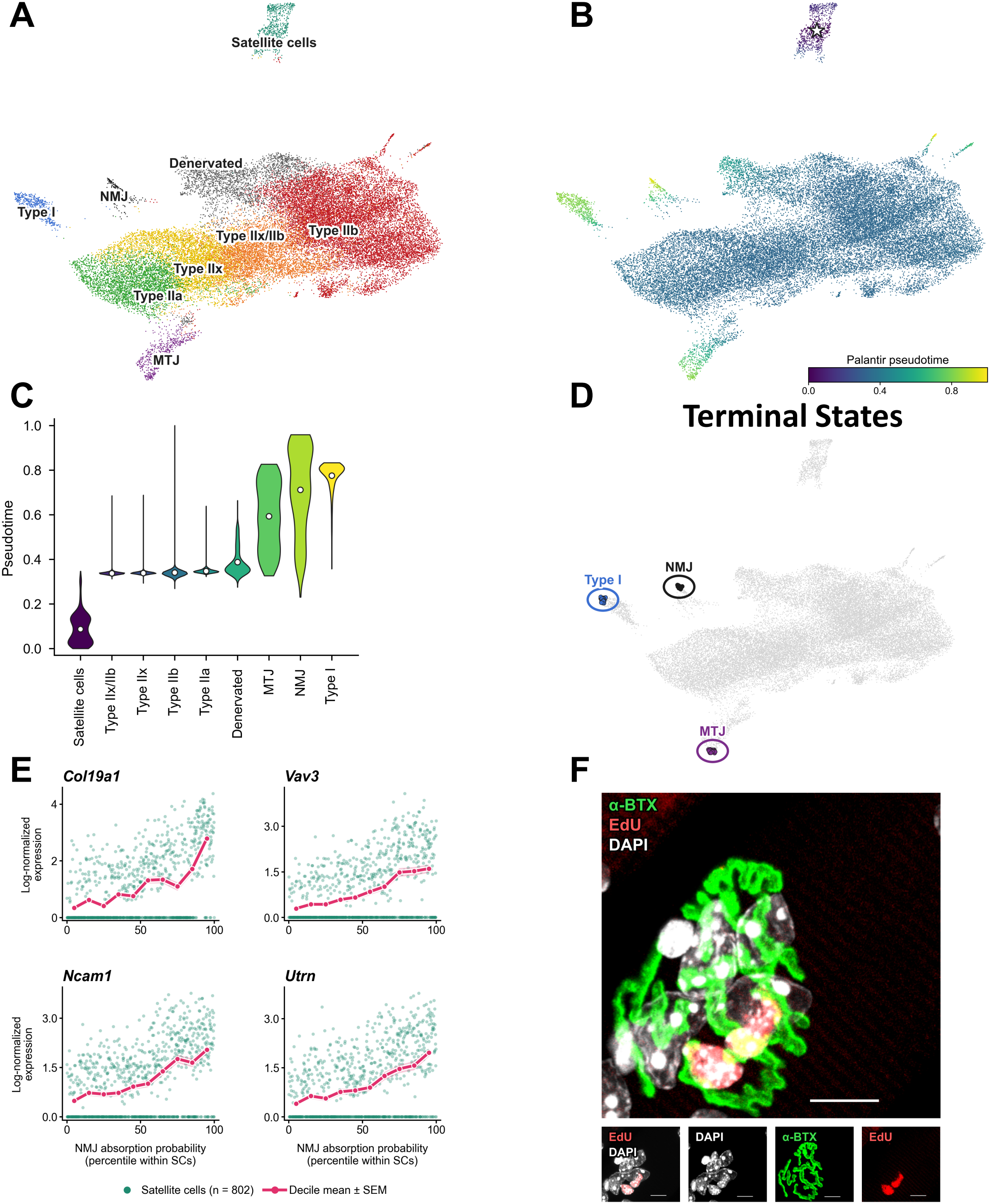
Single nucleus transcriptomic trajectory inference suggests satellite cells preferentially contribute to subsynaptic myonuclei after ACL injury in mice. (A) Uniform Manifold Approximation Projection (UMAP) dimension reduction plot of combined Healthy and ACLT limb mouse quadriceps satellite cells and myonuclei from single nucleus RNA sequencing data 7-days post-ACLT. (B) Palantir pseudotime ordering of satellite cells and myonuclei. (C) Distribution of pseudotime values per nucleus across satellite cell and myonuclear clusters. (D) Terminal transcriptional states identified by CellRank. (E) Log1p normalized expression of *Col19a1*, *Vav3*, *Ncam1*, and *Utrn* among satellite cells as a function of percentile rank of NMJ cluster absorption probability (predicted probability of NMJ targeting of satellite cells). (F) Representative image of EdU+ satellite cell-derived myonucleus residing in a subsynaptic position at the neuromuscular junction. Scale bar=50µm.

## Discussion

Our primary finding was that genetic depletion of satellite cells prolonged the atrophic response to ACLT in mice, altering gene expression within muscle suggestive of disrupted architecture and function. These data substantiate satellite cells as putative causal effectors underlying poor recovery of atrophied muscle following joint injury, distinguishing the response observed with disuse atrophy (Jackson *et al*., 2012a). Satellite cell influence occurred despite negligible satellite cell-derived myonuclear accrual. In patient muscle samples, the loss of satellite cell abundance correlated with the degree of atrophy, also in the absence of large perturbations to myonuclear density. Finally, exploratory trajectory inference analysis suggests that satellite cells may preferentially contribute to subsynaptic myonuclei after ACLT.

Satellite cell depletion did not alter the atrophic response at our acute post-injury time point, similar to findings observed in disuse atrophy (Jackson *et al*., 2012a) and thermal injury (Finnerty et al., 2017b). At a more chronic timepoint post-ACL injury, we observe minimal recovery of fiber atrophy in satellite cell deplete mice, whereas satellite cell replete mice no longer display statistically significant atrophy. This temporal distinction was further mirrored in the same genetic model exposed to a scald burn injury and studied across timepoints of recovery (Finnerty *et al*., 2017b). A key distinction between the prior work in thermal injury and the current joint injury model is that thermal injury stimulates a substantial degree of satellite cell fusion (∼20% of fibers contain an EdU+ myonucleus), whereas joint injury does not appear to stimulate a high degree of satellite cell fusion. Observations in the thermal injury model are unsurprising as it was a penetrating burn, involving myonuclear loss, direct muscle fiber damage, more severe atrophy, and a visible regenerative response (Finnerty *et al*., 2017b). Across several studies in patient samples and rodent models, there is no evidence for direct muscle fiber damage following ACL injury (Brightwell *et al*., 2023; Flück *et al*., 2018; Fry et al., 2016; Hunt et al., 2022; Keeble et al., 2026b; Keeble et al., 2024; Latham et al., 2024; Noehren *et al*., 2016a; Peck et al., 2019; Wen et al., 2023). In the absence of direct tissue trauma, the stimulus for satellite cell fusion may be lacking following joint injury.

The nature of satellite cell contributions to prolonged atrophy and disrupted gene expression following ACL injury therefore becomes more intriguing. There is abundant evidence for non-fusogenic contributions of satellite cells to muscle adaptation; through extracellular vesicle signaling (Fry et al., 2017b; Fry et al., 2014a; Murach et al., 2020; Murach et al., 2021) and hormone/growth factor signaling (Brack et al., 2007; Christov et al., 2007; Iezzi et al., 2004), among others. Following ACL injury, satellite cells may signal to muscle fibers via secreted factors and/or direct membrane contact across the narrow cleft adjacent to the sarcolemma. Resulting receptor and second-messenger cascades (e.g. calcium) may alter transcription factor activity in resident myonuclei.

Further, satellite cells may mediate skeletal muscle gene expression via epigenetic regulation in resident myonuclei (Murach et al., 2025), and we have shown marked alterations in myonuclear DNA methylation after ACL injury (Thomas et al., 2026a). Satellite cell replete mice showed greater preservation of genes associated with sarcoplasmic reticulum function and myofibril assembly in the ACLT limb as compared to satellite cell deplete mice. Our trajectory inference analysis suggests that satellite cells may contribute to the subsynaptic myonuclei population, which could help preserve neuromuscular integrity after ACL injury. This parallels our recent observation that satellite cell-derived myonuclei adopt NMJ and MTJ transcriptional states after fusion during mechanical overload (Thomas et al., 2026b). Compelling clinical and preclinical evidence suggests injuries to the ACL disrupt the NMJ within knee extensor muscles (Fry *et al*., 2017a; Hunt *et al*., 2022; Keeble et al., 2026a; Lepley et al., 2019), and provision of subsynaptic myonuclei may be another mechanism whereby satellite cells support muscle recovery (Larouche et al., 2021; Liu et al., 2017; Liu et al., 2015). We acknowledge the low overall abundance of EdU+ myonuclei in our results, but perhaps when concentrated at specialized regions of the muscle fiber the effect can still be meaningful.

Our study is not without limitations. Data reported in patients from our lab and others suggests a relative decline in satellite cell abundance ∼20-40% with ACL injury (Fry *et al*., 2017a; Noehren *et al*., 2016a; Parstorfer *et al*., 2021); in our mouse model we achieved >90% depletion of satellite cells, far in excess of clinical observations. Perhaps the greater relative loss heightens the effect on muscle recovery. Our animals do not undergo surgical reconstruction after injury; this limitation is placated as patients show alterations in satellite cell abundance with ligament injury alone (Fry *et al*., 2017a; Noehren *et al*., 2016a). Unfortunately, our current results shed little light on factors that lead to the loss of satellite cells in patients, as we do not observe concomitant satellite cell loss in our satellite cell replete mice.

In conclusion, we provide evidence that loss of satellite cells hinders recovery of muscle fiber size after joint injury. Satellite cells further contribute to robust alterations in gene expression that govern muscle function, and satellite cells exert influence within knee extensor muscles largely in the absence of myonuclear donation. Our findings provide context specificity for satellite cells in muscle atrophy, further distinguishing joint injury from disuse.

## Methods

### Human Subjects

Human participation in this study was approved by the University of Kentucky Institutional Review Board (protocol # 43046) and performed in accordance with the ethical standards of the 1964 Declaration of Helsinki. Twenty-five (9M, 16F) total subjects aged 15-35 years who had sustained a unilateral ACL injury with or without concurrent ipsilateral meniscal injury during sport participation were recruited to participate in this study. All subjects received bone-patellar-bone autograft ACL reconstruction (ACLR). All surgeries were performed at the University of Kentucky Hospital.

### Muscle Biopsies

Percutaneous muscle biopsies were obtained from the vastus lateralis of the injured and non-injured limbs immediately prior to ACLR. Follow-up muscle biopsies of the vastus lateralis were obtained from the injured limb 1-week and 4-months post-ACLR using a Bergstrom muscle biopsy method (Shanely et al., 2014). Approximately 100 mg of tissue was obtained. A portion of the sample was mounted in OCT, flash frozen in liquid nitrogen–cooled 2-methylbutane, and stored at –80°C until further analysis. Another portion was fixed for 48 hours in 4% paraformaldehyde (PFA) and subsequently stored in PBS at 4°C. Samples were.

### Experimental Design (human)

Male and female patients who had sustained an ACL injury and elected to undergo bone-petallar-bone autograft reconstruction were enrolled to participate. Immediately prior to reconstruction surgery, vastus lateralis muscle biopsies were obtained from Healthy and injured limbs. Patients were fully weight bearing at the time of surgery and muscle biopsy sample collection. Following surgery, patients underwent community-based physical therapy and reported back for follow-up muscle biopsies of the injured limb at one week and four months post-surgery to assess muscle specific phenotypical changes.

### Animal Model

Animal care and experimentation was conducted under the University of Kentucky Institutional Animal Care and Use Committee (protocol #2019-3241). All mice were housed in a temperature-controlled room on a 14:10 light:dark cycle and provided chow and water *ad libitum*. Mice were 4-months of age at the time of ACLT.

The Pax7-DTA mouse was generated by crossing a Pax7^CreER/CreER^ mouse (Jax strain #017763) with a Rosa26^DTA/DTA^ mouse (Jax strain #010527) on a B6.129 background, allowing for tamoxifen-inducible depletion of satellite cells, as previously described (Englund *et al*., 2020a; Fry *et al*., 2015; Jackson et al., 2015b; Jackson *et al*., 2012b; Kirby et al., 2016; McCarthy et al., 2011a; Wen et al., 2021b). Mice were humanely euthanized under anesthesia (2.5% isoflurane) by cervical dislocation and exsanguination. Mice used for snRNAseq were on a C57BL/6J background and were 4-months of age at time of ACLT.

### Experimental Design (mouse)

Mice were first randomized to either the satellite cell depleted group (SC-) or the satellite cell retained group (SC+). SC- mice received an intraperitoneal injection of tamoxifen at a dose of 2.5 mg/day for five consecutive days, whereas SC+ mice received a treatment vehicle control (15% ethanol in sunflower seed oil) as previously described (Englund *et al*., 2020a; Fry *et al*., 2015; Jackson *et al*., 2015b; Jackson *et al*., 2012b; McCarthy *et al*., 2011a; Wen *et al*., 2021b). Within SC- and SC+ groups, mice were further randomized to undergo euthanasia and tissue collection at either 7- or 28-days post ACLT. Mice assigned to the 28d timepoint received 100 µL of 5-ethynyl-2’-deoxyuridine (EdU; 1.5 mg/mL) 3 days/week following ACLT to label satellite cell derived myonuclei accrued after ACLT.

### ACL transection (ACLT) surgery

Surgical ACLT was performed on a single limb for all mice, with the contralateral hind limb serving as an internal healthy control, similar to our prior work (Brightwell *et al*., 2023; Keeble et al., 2023). Briefly, the surgical limb of anesthetized mice was shaved and prepared with povidone-iodine scrub. A 3 mm longitudinal incision was made over the distal patella to proximal tibial plateau. The joint capsule was opened by incision. The infrapatellar fat pad over the intercondylar area was dissected and the patellar tendon gently dislocated laterally to expose the femoral-tibial joint, allowing visualization of the ACL. The ACL was completely transected via scalpel under a stereo dissecting microscope. Damage to the posterior cruciate ligament was avoided. The incision was closed with a suture, and the mouse was placed in a clean cage over a heat pad and monitored for recovery.

Transection was confirmed with a positive anterior drawer. Mice were monitored regularly throughout the post-surgical time course for signs of pain and inflammation and to confirm proper healing of the incision site.

### Immunohistochemistry and Image Analysis

7µm sections were cut from human muscle biopsy samples or lateral half of quadriceps muscles from mice. Sections were air dried at room temperature for 1 hour and stored in -20°C thereafter until the time of staining. Mouse sections were fixed in 4% PFA for 7 minutes. Antigen retrieval was then performed, submerging slides in 10mM, 6.5pH sodium citrate (NaC) solution and 65°C water bath then set to 92°C. Slides were then removed from the water bath 10 minutes after reaching 88°C and cooled until equilibrated at room temperature. Following antigen retrieval, Endogenous peroxidases were blocked with 3% hydrogen peroxide in PBS for 7 minutes. Slides were then incubated in 5% mouse-on-mouse IgG blocking solution (Vector, no. MKB-2213) for 1 hour.

Mouse and human slides were incubated 1 hour in 1% TSA blocking solution (#B40933, component D; Invitrogen). Slides were then incubated overnight at 4°C in rabbit anti-laminin (1:100 in TSA blocking solution; cat# L9393; Sigma-Aldrich) and mouse IgG1 anti-Pax7 (1:100 in TSA blocking solution; Developmental Studies Hybridoma Bank) antibodies. After washing the next day, slides were incubated in goat anti-mouse biotinylated secondary antibody (1:1000 in PBS; no. 115- 065-205; Jackson ImmunoResearch) and goat anti-rabbit AF647 (cat# A-21244, ThermoFisher; 1:250 in PBS) for 70 min at room temperature. Slides were reacted with streptavidin-horseradish peroxidase (SA-HRP; 1:100 in PBS) and then AF488 tyramide (1:250 in PBS), both included with the tyramide signal amplification (TSA) kit (#B40933; Invitrogen). Slides were co-stained with 4’,6-diamidino-2-phenylindole (DAPI, no. D35471; Invitrogen) before being mounted with Vectashield fluorescent mounting medium (Vector Laboratories). Images were captured at 100× total magnification at room temperature with a Zeiss upright microscope (AxioImager M2; Zeiss). Satellite cell abundance was assessed as previously described (D’Lugos et al., 2019; Finnerty et al., 2017a). Briefly, Pax7+/DAPI+ loci residing within the laminin border were counted as satellite cells by a single assessor blinded to group assignment. Satellite cell abundance was normalized to fiber number for each specimen. Cross-sectional area was analyzed using MyoVision, an automated image analysis software (Wen et al., 2018).

### Single Muscle Fiber Analysis

15-20mg of human or mouse quadricep muscle from ACL injured and healthy limbs was fixed at resting length in 4% PFA for 48 hours. Following fixation, muscle samples were stored in PBS at 4°C until further analysis. Muscle fiber bundles were obtained by manual dissection, incubated in 40% NaOH and continuously mixed for 2 hours to dissociate extracellular matrix (ECM) and ECM-resident cells. Following this incubation, fiber bundles were washed with PBS in a 100 µm cell strainer. Fiber bundles were then placed in PBS and triturated for 3 minutes to dissociate single fibers from fiber bundles. Individual fibers were then incubated in 50 µL of PBS and 10 µL of 4’,6-diamidino-2-phenylindole (DAPI) diluted 1:10,000 in PBS from 5 mg/mL stock for 4 minutes. Fibers were then pipetted onto slides and mounted with VectaShield mounting medium (Vector Laboratories) to preserve DAPI fluorescence.

Slides were imaged using an automated upright fluorescent microscope at 100x total magnification (AxioImager M2, Zeiss Microscopy, Germany). Images were obtained by capturing image slices throughout the full Z-range for each fiber to detect all myonuclei within the fiber being imaged. 10 Z-stacked fiber images were obtained from each muscle sample to assess fiber volume, myonuclear density, and myonuclear domain.

### Bulk tissue RNA sequencing

Quadriceps muscles were collected from both SC+ and SC- ACLT and Healthy limbs at 7-days post-ACLT. RNA was then isolated and sequenced by Novogene (Sacramento, CA). Raw FASTQ files were aligned to the mm39 genome using STAR aligner (Dobin et al., 2013) and output SAM files were converted to BAM format and indexed prior to gene count acquisition using HTseq. Raw counts were normalized using DESeq2 normalization algorithm prior to differential gene expression analysis. Differentially expressed genes were determined at the Benjamini-Hochberg FDR adjusted p-value threshold of 0.05. In the case where FDR adjustment yielded no differentially expressed genes (SC+ ACLT vs SC+ Healthy), non-adjusted raw p-value threshold of 0.05 was used to determine statistical significance. Gene ontology analysis was performed independently on upregulated and downregulated genes that were differentially expressed using the FDR adjusted p-values in the SC- ACLT vs SC- Healthy limb comparisons only. Quadriceps bulk RNA-sequencing data are deposited in Gene Expression Omnibus: GSE355299.

### Single Nucleus RNA-sequencing

Single nucleus RNA-sequencing data were generated from wild type mice who underwent unilateral ACLT. Quadriceps muscles were collected 7-days post-ACLT. For each limb (Healthy and ACLT), approximately 75 mg of frozen quadriceps muscle pooled from four mice was used for nuclei isolation. Muscle was mechanically minced with sterile scissors and dounced 25 times in homogenization buffer (10 mM HEPES, 60 mM KCl, 100 mM spermidine, 150 µM spermine tetrahydrochloride, 2 mM EDTA, 500 µM EGTA, 5 mM MgCl2, 5% sucrose in 50 mL of ultra-pure water) to liberate nuclei. Nuclear suspensions were passed through sequential 70, 40, and 20µm filters, spun at 500g x 5 min and resuspended in 300 µL of resuspension buffer (2% BSA in PBS with 1 µL SUPERase RNase Inhibitor (#AM2696, ThermoFisher). Isolated nuclei were then loaded onto a 10x chromium controller for barcode labelling. snRNA-seq libraries were generated using the Chromium GEM-X Single Cell 3′ Kit v4 (#PN-1000686; 10x Genomics). Following library construction, samples were sequenced on an Illumina NovaSeq 6000 at Novogene with a S4 flow cell and 150 bp pair-end reads.

Data sets were processed through the 10x Genomics pipeline, and CellRanger (v9.0.1) was used for sequencing data pre-processing and alignment. Sequenced reads were demultiplexed and converted to fastq format. Single nucleus reads were then aligned to the GRCm39/mm39 (mouse) genome with include-introns set to “true” to include unspliced mRNA. CellRanger h5 output files contained filtered count matrices labeled with gene symbols and nuclei barcodes for the Healthy and ACLT limb libraries. These data were then further processed using the Scanpy Python package (v1.12; Python v3.13) (Wolf et al., 2018). Nuclei with 1% or greater reads mapping to mitochondrial genes were excluded along with nuclei containing fewer than 200 or at least 5,000 detected genes, and genes detected in fewer than three nuclei were removed, leaving 37,791 nuclei passing quality control (Healthy, 21,703; ACLT, 16,088). Data from filtered nuclei were then normalized to 10,000 counts per nucleus, log transformed (log1p), and scaled to zero mean and unit variance (maximum value of 10). Data from the two limb libraries were combined without batch integration to identify nuclear populations. Integration was omitted because only two libraries (one library per limb) were used and integration would remove the effect of ACLT compared to Healthy as biological and technical differences between only two libraries are indistinguishable to existing integration approaches. Dimension reduction was performed using a Principal Component Analysis (PCA) using the top 2,000 genes with highest dispersion (selected within each limb library and ranked across both) and the first 30 principal components. Unsupervised graph-based clustering was subsequently performed with the Leiden algorithm (leidenalg v0.11.0) (Traag et al., 2019) on a 15-nearest-neighbor graph using a resolution of 1.0, yielding 26 clusters. Data were visualized using a Uniform Manifold Approximation and Projection (UMAP; umap-learn v0.5.11). P-values were corrected for false-discovery (FDR) using the Benjamini–Hochberg procedure and reported as adjusted p-values.

Nuclear identities were assigned to clusters using established nuclei-specific marker genes (fiber type-specific myonuclei: *Myh7* (Type I), *Myh2* (IIa), *Myh1* (IIx) and *Myh4* (IIb); denervated myonuclei: *Runx1*, *Fbxo32*; NMJ myonuclei: *Colq*, *Musk*, *Chrne* and *Ache*; MTJ myonuclei: *Col22a1*; satellite cells: *Pax7*; fibro-adipogenic progenitors: *Pdgfra*; endothelial cells: *Pecam1*; macrophages: *Adgre1*; smooth muscle cells: *Acta2*; adipocytes: *Plin1*). Subcluster analyses were performed on satellite cells and myonuclei (802 satellite cells and 32,397 myonuclei) using the same general procedure described above, recomputing 50 principal components from the same 2,000 genes and a 30-nearest-neighbor graph. Quadriceps single nucleus RNA-sequencing data are deposited in Gene Expression Omnibus: GSE314366.

Trajectory analysis was performed on this satellite cell and myonuclear subset. The trajectory root was the satellite cell closest to the satellite cell centroid in UMAP space. Pseudotime was computed from this root with Palantir (v1.4.5; Python v3.12) (Setty et al., 2019), using 10 diffusion components calculated from the 50 principal components (30 nearest neighbors) and 1,200 waypoints. A pseudotime-directed transition matrix was computed on the 30-nearest-neighbor graph with the PseudotimeKernel of CellRank (v2.2.0) (Weiler et al., 2024). Macrostates were estimated with the generalized Perron cluster cluster analysis (GPCCA) estimator (pyGPCCA v1.0.4; 4 to 12 macrostates, number selected by the minChi criterion; Schur decomposition with PETSc/SLEPc v3.26) (Reuter et al., 2019), which identified satellite cell, NMJ, MTJ, Type I and Type IIb macrostates. The NMJ, MTJ and Type I macrostates were set as terminal states, selected for their concordantly high pseudotime values. The probability of each nucleus being absorbed into each terminal state (absorption probability) was computed. To identify NMJ-associated transcripts in satellite cells, the log-normalized expression of each gene detected in ≥ 10% of satellite cells (5,076 genes) was correlated with NMJ absorption probability across satellite cells (Spearman). A partial Spearman correlation adjusting for log total UMI count and doublet score was also computed; doublet scores were calculated for each limb library with Scrublet (Wolock et al., 2019) as implemented in Scanpy. P-values from both tests were corrected for FDR (Benjamini–Hochberg; SciPy v1.16.3, statsmodels v0.14.6). Genes were considered NMJ-associated if they were among 42 canonical NMJ/subsynaptic genes, were NMJ myonuclear marker genes, and were positively correlated with NMJ absorption probability in both tests (FDR adjusted p<0.05). Six genes met these criteria (*Col19a1*, *Ncam1*, *Vav3*, *Utrn*, *Phldb2* and *Prkar1a*), and the four with the strongest adjusted correlations are shown in Figure 4E. For display, satellite cells were ranked by NMJ absorption probability (percentile within satellite cells), and expression was summarized as the mean ± SEM of each decile.

### Statistical Analysis

Paired t-tests were used for direct limb comparisons between Healthy and ACL injured or ACLT limbs for humans and mice, respectively. One-way ANOVAs were used to determine differences in muscle fiber cross-sectional area and satellite cell abundance in humans. 2-way ANOVAs were used to determine differences between SC+ and SC-, 7- and 28-days post ACLT mice (factors: limb: Healthy/ACLT and SC status: SC+/SC-). In the cases of testing groups with unequal variance, Welch’s corrected t-test was used. Tukey’s multiple comparison was used for all one-way and two-way ANOVAs. In cases of subject dropout prior to study completion, mixed effects model ANOVAs were used with Dunnett’s multiple comparisons. No values were dropped for any human or mouse analyses. Data are presented as mean ± SD with individual data points overlaid on bar charts. Significance was set at P < 0.05.

## Declaration of generative AI use

During preparation of this work the authors used Claude Opus 5.5 to draft technical details of computational methods to ensure accuracy in reporting, reproducibility, and full transparency.

## Conflict of Interest

YW is the founder of MyoAnalytics LLC.

## Acknowledgments and Grants

This work was supported by National Institutes of Health grants R01AR072061 and R01AR083375 to CSF. YW was supported by P20GM156679. This work is the result of NIH funding, in whole or in part, and is subject to the NIH Public Access Policy. Through acceptance of this federal funding, the NIH has been given a right to make the work publicly available in PubMed Central. Figures 1A and 2A were generated using BioRender.

## Availability of Data and Materials

The datasets generated and analyzed during the current study are available in the Gene Expression Omnibus (NCBI/GEO) repository: GSE355299 (https://www.ncbi.nlm.nih.gov/geo/query/acc.cgi?acc=GSE355299 bulk RNA-sequencing), GSE314366 (https://www.ncbi.nlm.nih.gov/geo/query/acc.cgi?acc=GSE314366 single nucleus RNA-sequencing). Both are publicly available as of the date of publication.

## Declarations

Competing interests:

YW is the founder of MyoAnalytics, LLC. The authors declare no other competing interests.

Author Contributions:

Conceptualization: NTT, CSF

Methodology: NTT, CRB, CML, ARK, SGV, HCW, EM, MGO, CS, MW, CF, AVS, BN, CSF

Analysis: NTT, CSF Bioinformatics: NTT, YW Funding acquisition: CSF Supervision: CSF

Writing – original draft: NTT, CSF

Writing – review & editing: NTT, CRB, CML, ARK, SGV, HCW, EM, MGO, CS, MW, CF, AVS, YW, BN, CSF

